# Factors affecting SNP array imputation accuracy in apple (*Malus domestica* Borkh.)

**DOI:** 10.64898/2026.11.30.770154

**Authors:** Daniel Edge-Garza, Mulusew Fikere, Kate Evans, Cameron Peace, Craig Hardner, Elizabeth M. Ross

## Abstract

To enable genomic prediction, complete accession-by-marker relationship matrices are required. However, integrating existing genomic datasets is challenging because different studies often use different genotyping platforms. Genotype imputation has therefore become an increasingly important approach for inferring missing genotypic data. This study evaluated the accuracy of genotype imputation when integrating three apple (*Malus domestica* Borkh.) datasets, genotyped with either an 8K, 20K, or 480K SNP array representing low, intermediate, and high marker densities, respectively. Two imputation approaches – a population-based probabilistic method and a family-based deterministic method – were evaluated for their ability to impute non-randomly missing genotypes across apple datasets with different marker densities. Across all scenarios, the probabilistic approach consistently outperformed the deterministic approach when imputing datasets with limited family structure. Imputation from the intermediate-density apple dataset achieved higher accuracy than imputation from the low-density dataset. In addition, a two-step imputation strategy (low- to intermediate- to high-density) resulted in slightly lower accuracy than direct single-step imputation from low to high density. Reduced imputation accuracy and increased variability were associated with low minor allele frequency, low linkage disequilibrium, small reference panel size, and greater physical distance between imputed and reference markers. The Beagle dosage R² statistic was strongly correlated with observed imputation accuracy (r²) but was inflated. Based on the Beagle dosage R², the estimated imputation accuracies of the low- and intermediate-density datasets were 0.76 and 0.91, respectively, when imputed to the high-density array. These results indicate lower imputation accuracy and consequently higher imputation error for low-density datasets. Further investigation is warranted to determine whether incorporating pedigree information could significantly improve imputation accuracy for sparsely genotyped apple accessions.

## 1 Introduction

Tree fruit breeding is increasingly adopting genomic technologies to increase selection efficiency and decrease generation time, thereby increasing the rate of genetic gain ^[1]^. Statistical methods that leverage genomic information produced by these technologies have been applied extensively across species (e.g., ^[2,3]^). In genomic prediction, genome-wide DNA marker (e.g., SNP) data from each accession are used to predict that accession’s genetic merit, as opposed to relying on direct phenotyping. The effect of each marker is first estimated in a “reference” population where both genotype and phenotype are known. Then, in subsequent individuals (termed the test population), genetic merit is estimated using the calculated marker effects and genotype information. This approach requires genotypic data for a common set of DNA markers shared between the reference and test populations ^[4]^.

In apple, there are multiple SNP genotyping arrays that are currently or have historically been used. The first two genome-wide SNP marker arrays were developed by different research groups ^[5,6]^ using similar array technology and sharing 42% of the markers on the smaller of the two arrays. The development of increasingly higher-density arrays within research groups ^[7,8]^ has left existing datasets with substantial non-randomly missing marker data. One approach to filling in this missing information is to re-genotype samples using newer technology. However, high costs, discontinued production of marker arrays, and removal of trees might prohibit direct filling in of missing data. Methods are therefore needed for in silico harmonization of genome-wide SNP datasets to high marker density as required to enable genomic analysis on a global scale.

Genotype imputation can be used to infer missing data when integrating datasets generated using different marker platforms ^[9]^. Imputation methods can be broadly classified into probabilistic methods ^[10]^ and deterministic methods ^[11,12]^. Both approaches rely on linkage disequilibrium, which is the non-random association between alleles at two or more loci ^[11–13]^. Probabilistic methods use statistical models, such as hidden Markov models ^[10,14]^, which first cluster statistically associated segments of alleles (haplotypes), use the unique path of every haplotype through every marker to assign state and emission probabilities at intersecting markers between the reference panel and imputed dataset, and then use these probabilities to infer the missing genotype information. Deterministic methods, by contrast, attempt to infer missing haplotypes by matching windows of intersecting target and reference markers ^[12]^. As these programs assume some familial relationships, window sizes start large and slide across the linkage groups until a match of all reference markers in the window is found. If no match is found, the windows are reduced in size and a new iteration proceeds. The process is repeated until a match between all intersecting markers in the window is found, after which the missing haplotype is inferred ^[12]^.

Previous studies have suggested that probabilistic methods may offer an advantage over deterministic methods when pedigree information is incomplete or unavailable ^[15]^. Probabilistic methods explicitly model uncertainty in haplotype assignments and missing genotypes, whereas deterministic methods primarily rely on identifying matching haplotypes using rule-based procedures. Although deterministic methods can exploit pedigree information to improve haplotype identification ^[12]^, the absence of such information may increase ambiguity when multiple haplotypes are compatible with the observed genotypes, potentially leading to errors in imputing missing genotypes. Probabilistic methods may therefore provide an advantage in imputation accuracy when pedigree information is unavailable.Imputation has been applied to humans, animals, and crops (e.g., ^[16–18]^) to consolidate datasets and to enable the inclusion of ungenotyped loci in genome-wide association studies and other genomic analyses ^[19,20]^. High imputation accuracies have been achieved in human and animal populations ^[21]^. Many of these studies had access to large, validated reference populations sequenced at high density with known relatedness to the imputed validation animals or accessions ^[22]^. Some studies have shown increased genomic prediction accuracy using these imputed datasets ^[23]^, presumably because the genomic relationship matrix also models linkage disequilibrium between the markers and trait loci ^[19]^. Therefore, genotype imputation has the potential to enable the consolidation of disjointed existing datasets, which in turn might lead to increased genomic prediction accuracy.

Previous studies in livestock have also demonstrated that two-step imputation, in which genotypes are first imputed to an intermediate marker density before being imputed to a higher density, can achieve greater accuracy than direct one-step imputation ^[24]^. This improvement has been attributed to the availability of additional genotype information at the intermediate density, which may improve haplotype reconstruction during the subsequent imputation step ^[25]^. However, the relative performance of these approaches has not been systematically evaluated for apple datasets generated using different SNP arrays.

In apple, the accuracy of imputation has rarely been studied outside well-defined families, with the seedlings of these families serving as the source of missing DNA information and their parents contributing to the reference set, e.g. ^[26,27]^. Jung et al ^[27]^ reported an imputation correlation of 0.95, although validation was limited to closely related families. DNA information has been imputed for more distantly related individuals or populations in apples, e.g., ^[26,28]^. However, achievable imputation accuracy has not been empirically evaluated at the broader population scale. Cazenave et al ^[26]^ used an allelic R² threshold of 0.7 to identify well-imputed markers, providing a precedent for assessing imputation quality in apple datasets lacking high-density validation genotypes. Whether similarly high imputation accuracy can be achieved across more diverse apple populations without explicit pedigree information remains uncertain. This study aimed to evaluate imputation accuracy using low-, intermediate-, and high-density apple SNP array genotypic datasets from multiple sources for large-scale genomic analyses. We hypothesized that: (1) probabilistic imputation methods would achieve higher imputation accuracy than deterministic methods, as evaluated using Beagle and FImpute, respectively, in this study; (2) a two-step imputation approach would increase accuracy relative to a one-step approach; and (3) high imputation accuracy would be achieved for a low-density dataset without pedigree information.

## 2 Materials and methods

### 2.1 Genotypic data

Three historical datasets motivated this study. Two of the datasets ^[29,30]^ were generated by publicly funded European and U.S. projects: FruitBreedomics ^[31]^ and RosBREED ^[32]^, and are available from the National Research Institute for Agriculture, Food, and the Environment (INRAE) portal ^[33]^ or the Genome Database for Rosaceae ^[34]^, respectively. The third dataset (Grove) was also generated by the RosBREED project, with publication of the dataset pending (Howard et al., manuscript in preparation). Each dataset contained genotypic data from a subset of markers from a different commercial apple array. The high-density FruitBreedomics dataset consisted of 1,266 cultivars, founders, and breeding material genotyped with 275,223 markers from the FruitBreedomics 480K Axiom apple SNP array ^[7]^. The low-density RosBREED dataset consisted of 823 cultivars, founders, seedling families, and other breeding material genotyped with 4,404 markers from the IRSC RosBREED Illumina 8K apple SNP array ^[6]^. The intermediate-density Grove dataset contained 205 collection accessions, each genotyped with 18,019 markers from the FruitBreedomics Illumina 20K apple SNP array ^[5]^.

### 2.2 Pre-imputation quality control

A series of pre-imputation filtering steps were taken to ensure maximum imputation accuracy without inflating the accuracy estimate. Each dataset was standardized for genetic identification and marker name, and duplicated data were consolidated into unique records ^[35]^ to facilitate aggregation of the datasets across multiple SNP platforms. For pairs of accessions sharing ≥95% genotype identity across common SNP markers, one accession was removed. Duplicate markers targeting the same locus and providing the same DNA information for all accessions were also removed, as were markers without a defined position on the GDDH13 v1.1 apple genome. Finally, markers with a minor allele frequency (MAF) < 0.005 or a call rate <10% for individuals genotyped on the respective array were removed. Phasing was completed using default settings (10 burn-in iterations plus 5 iterations) in Beagle 4.1 ^[36]^.

### 2.3 Genomic relatedness between apple accessions

To determine the underlying structure of the accessions across all three datasets, a principal component analysis was performed using a genomic relationship matrix (GRM), which captures relationships among accessions based on shared allelic variation across genome-wide markers. The GRM was constructed from the complete marker matrix according to VanRaden ^[37]^ using the G.matrix function of the snpReady package ^[38]^, which calculates the matrix according to the following equation:

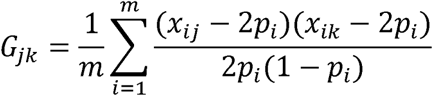

where j and k represent two accessions, m represents the number of markers (SNPs), and i represents a specific SNP. The term *x* represents the number of copies of the minor allele for the *j*_th_ or *k*_th_ accession at SNP *i* and *p_i_* is the frequency of SNP *i*. Any deviation of allele frequencies from the across-dataset mean was confirmed by measuring the fixation index (F*_ST_*) and inbreeding was measured by the inbreeding coefficient (F*_IS_*). All calculations were performed in R (version 4.2.0).

### 2.4 Construction of the reference panel

The high-density FruitBreedomics dataset underwent phasing and minor imputation of randomly missing (i.e., failed) genotypic data using Beagle v4.1 ^[36]^ to complete the haplotype library of the reference panel. The dataset was then randomly divided into subsets of equal numbers of accessions. The subsets were finally combined in various numbers to complete the reference panel, depending on the imputation scenario. The intermediate-density reference panel was constructed from the same reference subsets by masking data from markers that did not intersect with the intermediate-density array.

### 2.5 Comparison of imputation software

Two programs were used to compare imputation accuracy: Beagle v5.1 ^[10]^ and FImpute v3.0 ^[12]^. Beagle is an example of the previously described probabilistic methods based on linkage disequilibrium and uses a hidden Markov model (HMM) and clustering of localized haplotypes to infer identity by descent and linear interpolation to estimate missing genotypes ^[13]^. Because the default setting of one million reflects a human population for which the program was designed, this setting was reduced, as recommended, to 3000 to reflect a population of diverse apples. The gp (genotype probability) setting was set to ‘true’ to obtain Beagle Dosage R². All other default parameters were used, including a window size of 40 cM, an overlap of 2 cM, and aggregation of markers within 0.005 cM for comparison with previous studies. FImpute approaches imputation deterministically, using sliding windows to first search for long haplotypes, followed by increasingly shorter haplotypes until a match is found ^[12,25]^. The FImpute program did not have a setting for effective population size or prediction of accuracy. All other default parameters were used.

### 2.6 Effect of marker density on imputation accuracy

To compare the accuracy of imputations using datasets of differing densities, we performed five-fold cross-validation imputation studies from the low-to-high-density datasets, the low-to-intermediate-density datasets, and the intermediate-to-high-density datasets. For each fold, two of the reference subsets (n = 253) were combined (2n = 506) to form the high-density reference panel. One reference subset (n = 253) was used as the validation dataset (i.e., the dataset to be imputed). The number of reference markers used for imputation was determined by the availability of positioned markers that intersected each dataset. The reference panels and validation sets were rotated through each iteration of the three imputation scenarios until all accessions were used at least once as the imputed validation set (i.e., five iterations per scenario). Imputed SNP marker totals were summarized as the mean validation imputation accuracy for each marker for comparison.

### 2.7 Two-step imputation with intermediate reference panel vs direct low to high density imputation

To test whether a stepwise imputation strategy (i.e., low-density to intermediate-density, then intermediate-density to high-density) would provide higher imputation accuracy than one-step direct imputation from low to high density, a five-fold validation imputation was performed by first imputing a low-density dataset using the intermediate-density reference panel for each iteration. A second imputation using a separate high-density reference panel (256, HD panel ≠ ID panel) was then performed to impute the intermediate-density dataset generated in the first step to high density.

### 2.8 Impact of size of the reference sets

To determine the impact of reference panel size on imputation accuracy, we varied the number of accessions included in the reference panel. We combined 1, 2, 4, or 8 reference subsets (n = 125, n = 250, n = 500, or n = 1000 accessions, respectively) to serve as the reference panels and imputed the same 266 accessions to high density. We iterated through reference subsets, choosing a different subset for each iteration, until each was used once as a reference panel for each scenario.

### 2.9 Impact of the minor allele frequency, marker distance, and linkage disequilibrium

Minor allele frequency, distance, and linkage disequilibrium were tested for their effects on imputation accuracy. Minor allele frequency was grouped from 0 to 0.5 in bins of 0.1 before plotting accuracy as a function of these increasing bins. Distance was calculated as the difference between the physical positions of each imputed marker and its nearest reference marker and grouped in bins of 1 kb. Accuracy was then plotted as a function of these increasing bins. Linkage disequilibrium was calculated as

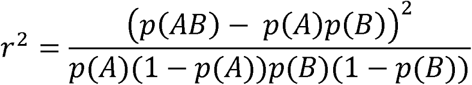

Where *p*(*AB*) is the frequency of haplotype *AB*, and the denominator represents the frequencies of each allele at the two respective loci. Then accuracy (r^2^) was plotted as a function of the linkage disequilibrium r^2^ (r^2^_LD_).

### 2.10 Imputation accuracy

Per-SNP imputation accuracy was determined using two statistics: the squared Pearson correlation coefficient (r²) and Beagle dosage R² ^[39]^. The squared correlation was chosen because it is less biased at low allele frequencies than the concordance statistic ^[40]^. The squared correlation depends on empirical values against which to compare imputed data ^[40]^. In the absence of these data, the Beagle dosage R² from the Beagle program ^[13,40]^ can be used to estimate marker imputation accuracy ^[26]^. For the five-fold validation and reference panel size imputations, Beagle dosage R² was plotted against r² to verify its reliability as a proxy for accuracy. A linear regression model was fitted to these plots to estimate the accuracy of the imputation of the low-density RosBREED and intermediate-density Grove datasets to high density. Statistically significant differences in mean marker imputation accuracy were also evaluated using linear models. The five-fold validation linear model was r^2^ ∼ imputation approach (program) × imputation scenario. Linkage disequilibrium (LD), distance to the nearest reference marker (minD), and minor allele frequency (MAF) were modelled as r^2^ ∼ LD + minD + MAF + LD×minD + LD×MAF + minD×MAF + LD×minD×MAF (data run for the highest performing approach and low-to-high density and intermediate-to-high density imputation scenarios). Another MAF linear model, following the equation r^2^ ∼ MAF bin (individual datasets run for each imputation approach and scenario), was run to determine at what MAF threshold imputation accuracy plateaued. A linear model for reference panel size (r^2^ ∼ reference panel size) was also used for comparison within and between imputation scenarios.

## 3 Results

### 3.1 Modest population structure was present across the three datasets

Population structure among the RosBREED, FruitBreedomics, and Grove datasets was low to moderate. PCA revealed a lack of discrete clustering, with substantial overlap among the three populations (Figure 1a). The RosBREED population exhibited greater dispersion across the first and second principal components than the FruitBreedomics and Grove populations, indicating a broader distribution of genetic variation within the sampled material. A modest level of differentiation was observed between the RosBREED population and the combined FruitBreedomics and Grove populations (F_ST_ ∼ 0.05), whereas differentiation between the FruitBreedomics and Grove populations was minimal (F_ST_ ∼ 0.005). No excess of heterozygotes or homozygotes was observed in the combined diploid populations, as indicated by the low F_IS_ value (-0.024).

**Figure 1.**
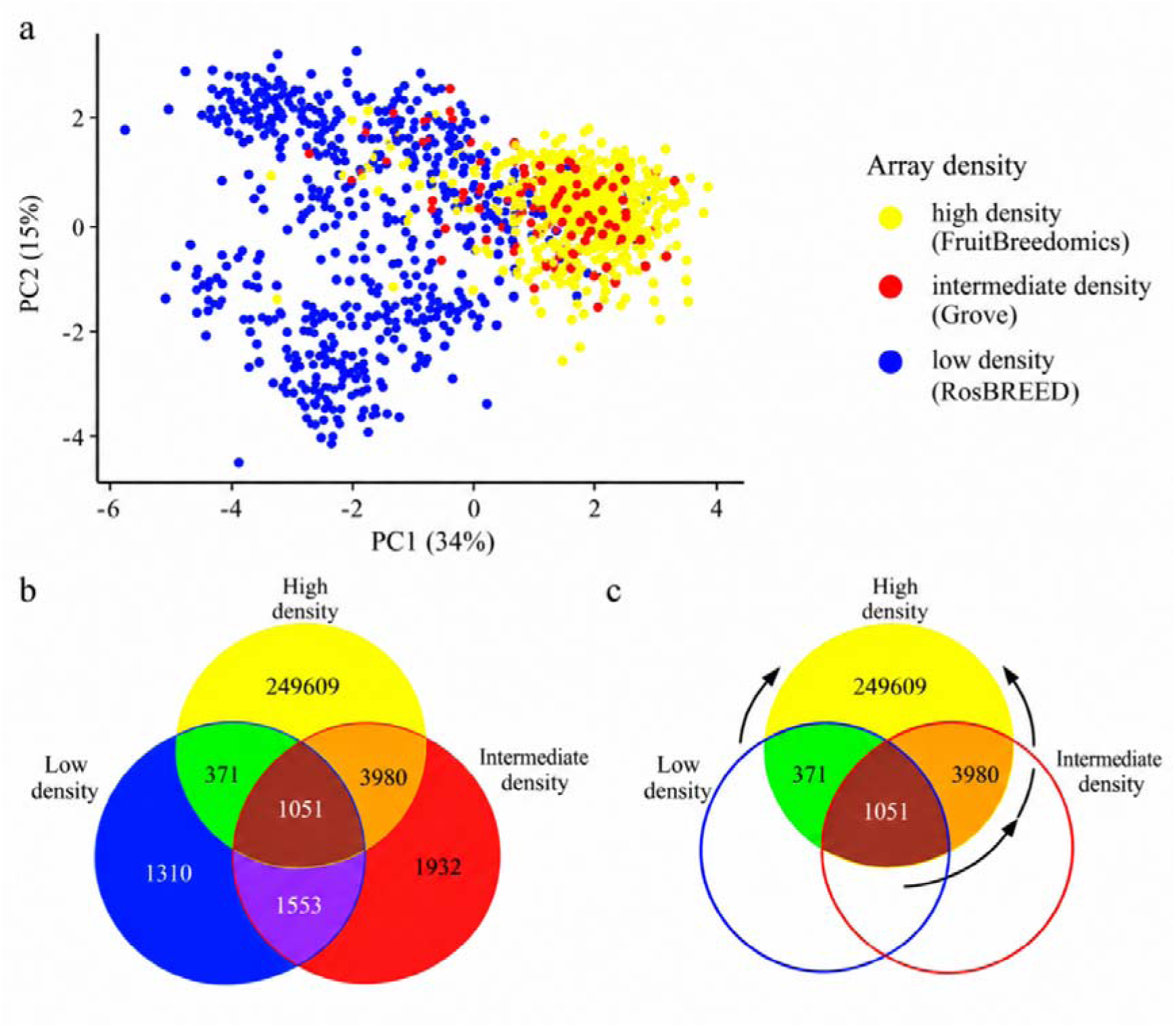
Data description. a) Principal component analysis (PCA) of the genomic relationship matrix of the three datasets (1,051 intersecting SNPs). The colors represent the distribution of coverage (“density”) for each of the commercial arrays (the array to which each accession belongs) and also the dataset (as each was genotyped with a single array). Proportion of overall variance explained by the principal components is shown on the axes in parentheses. b) Marker density of the three motivating datasets after filtration to retain markers with mapped positions on the GDDH13 v1.1 genome and resulting intersecting marker density of these datasets. The high-density marker data (yellow) is over 50x the size of the low-density marker data (blue) and 33x that of the medium-density data (red). Arrow represents the direction of imputation from lower densities to high density. c) Number of genotyped markers from the high-density FruitBreedomics dataset used for the five-fold validation studies, including the markers that intersect with the lower-density datasets. Arrows indicate imputation direction. Arrows to the left of each diagram: low directly to high density imputation; arrows to the right of diagram b: low to intermediate then intermediate to high density imputation.

### 3.2 A subset of markers for each array was retained for imputations

Only a subset of SNP markers from each dataset were assigned a physical position on the GDDH13 v1.1 genome (Figure 1b,c). This included 255,011 positioned markers from the high-density dataset (yellow circle), 4,285 positioned markers from the low-density dataset (blue circle), and 8,516 positioned markers from the intermediate-density dataset (red circle). Although all markers on the 20K array intersect with the 480K array ^[7]^, data for 3,485 of these intermediate-density markers were not present in the high-density dataset. As a consequence of imperfect overlap among these datasets, only one marker in common among all arrays can be found for every 250 high-density-array markers. Because five-fold validations were performed by comparing imputed masked alleles with empirical data, only a subset of the markers from Figure 1b could be used to assess accuracy using the squared correlation (Figure 1c). Therefore, the low-to-intermediate-density imputations included only the 1,051 reference markers that intersected the high-density array data, not the additional 1,553 markers that joined the low- and intermediate-density datasets (purple section of the Venn diagram in Figure 1b). The robust intermediate-density marker data available for five-fold validations were therefore just over 3.5 times that of the low-density marker data.

### 3.3 Imputation accuracy by array density

The incomplete intersection of reference marker data among the three arrays resulted in multiple one-step imputation scenarios that were used for five-fold validation from low to high density. This five-fold validation included an imputation using only reference markers that intersected with the intermediate-density array (Table 1, scenario 1), which allowed direct comparison with a two-step imputation scenario using the same markers (scenario 5). It also provided a series of incremental increases in reference marker numbers among datasets against which imputation accuracy could be compared (scenarios 1, 3, and 4). In total, the incomplete overlap among the datasets and their intersecting reference markers resulted in 15 imputation scenarios (Table 1) to evaluate the level of, and potential factors influencing, imputation accuracy. Scenarios 1–5 demonstrated the effect of different subsets of SNPs on imputation accuracy (Figure 2). The cross-validation imputations showed marker imputation accuracies ranging from 0.63 to 0.89 for Beagle and 0.41 to 0.72 for FImpute. The addition of 371 genome-wide reference markers intersecting the low- and high-density datasets to the 1,051 markers intersecting all three datasets resulted in Intermediate-to-high-density imputations (IDHD; Figure 2, scenario 4) produced the highest marker imputation accuracies (r² = 0.89 and 0.71 for Beagle and FImpute, respectively). Thus, a clear gain in imputation accuracy could be seen with incremental increases in reference marker density. These increases in accuracy were accompanied by reduced variation around the mean. The lowest density of reference markers (LDHD_jctLIH_) resulted in the highest variation in imputation accuracy, whereas the highest density of reference markers (i.e., IDHD) produced the least variation around the mean (Figure 2). The first quartile of IDHD imputation accuracy was also higher than the third quartiles of marker imputation accuracies for both the LDHD1step_jctLIH_ (scenario 1) and LDID (scenario 2) imputations (r² Beagle = 0.66 and 0.69, respectively, and r² FImpute = 0.41 and 0.51, respectively). Ranked accuracy followed the general pattern: IDHD > LDHD1step_jctLH_ > LDID > LDHD1step_jctLIH_ > LDHD2step_jctLIH_.

**Table 1.**
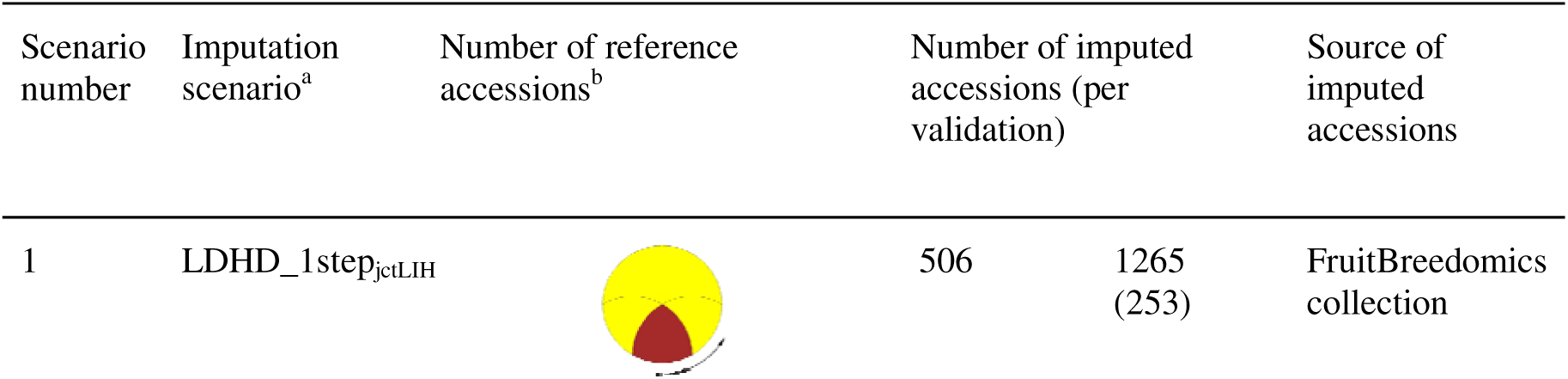
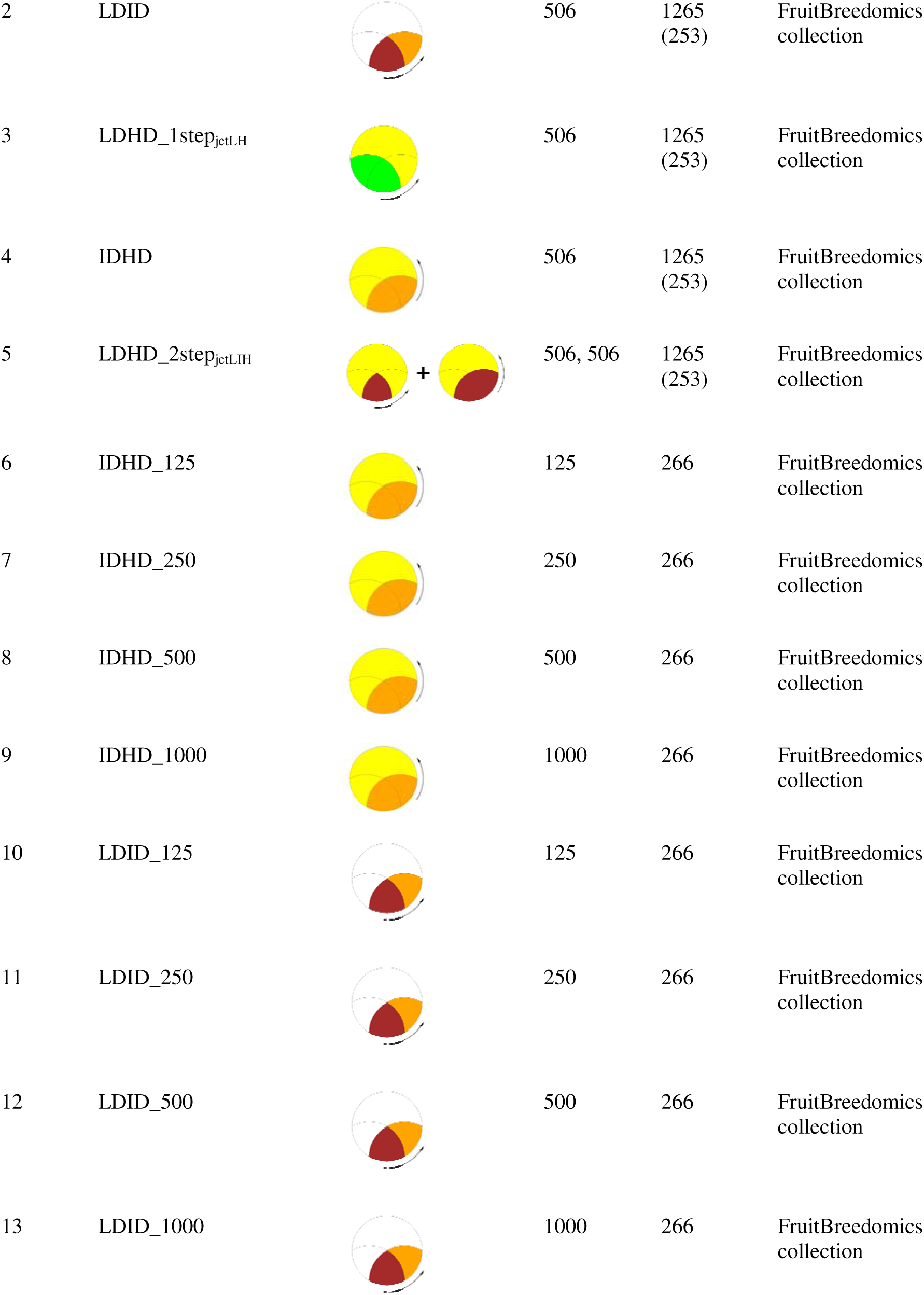
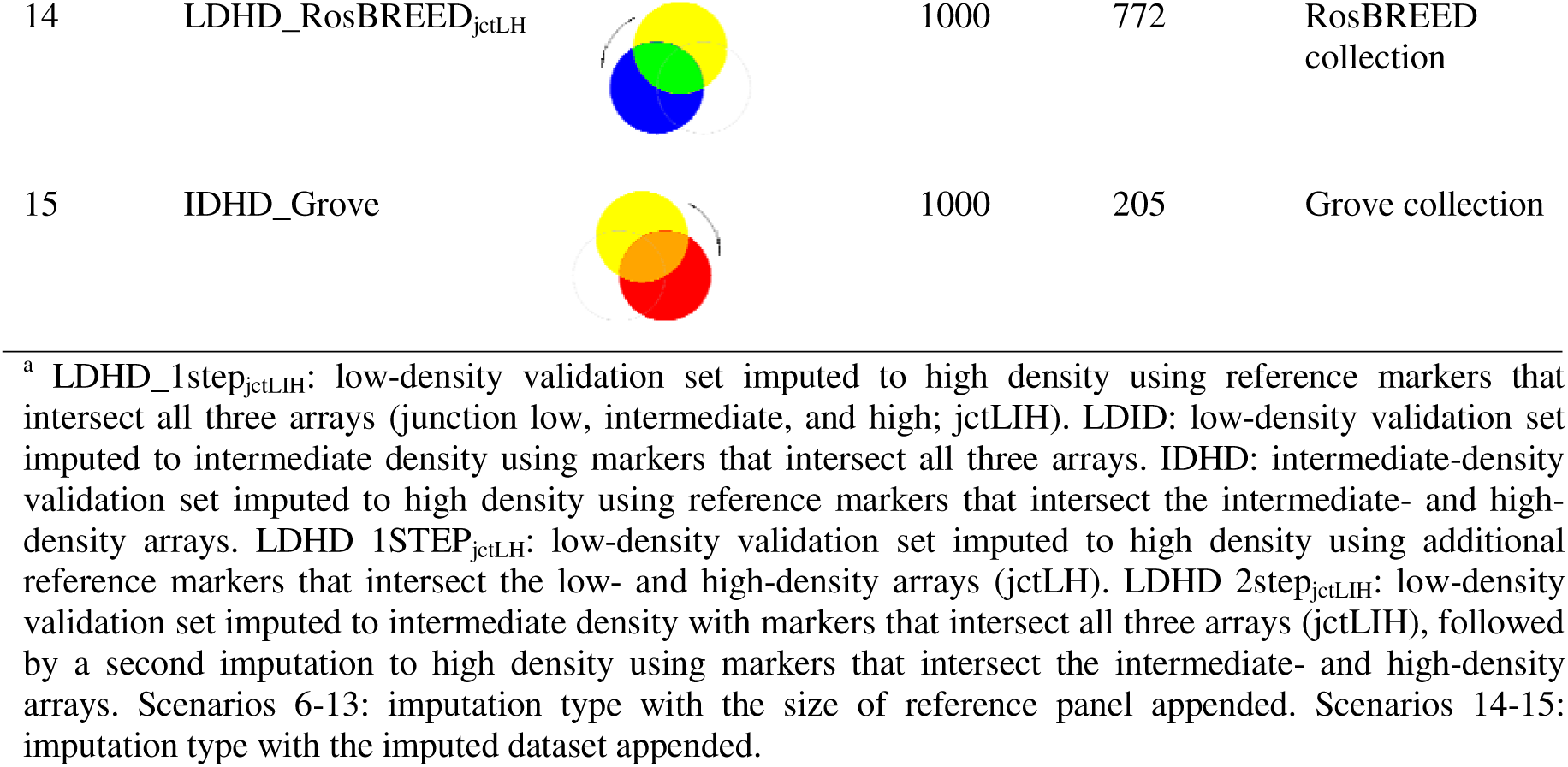
Imputation scenarios. For five-fold validations, each reference panel included 506 accessions, while each imputed validation set included 253. For reference panel size imputations, the reference panels varied from 125 to 1,000 accessions, while the imputed dataset included 266.

| Scenario number | Imputation scenario<sup>a</sup> | Number of reference accessions<sup>b</sup> | Number of imputed accessions (per validation) |  | Source of imputed accessions |
|---|---|---|---|---|---|
| 1 | LDHD_1step<sub>jctLIH</sub> |  | 506 | 1265 (253) | FruitBreedomics collection |
| 2 | LDID |  | 506 | 1265 (253) | FruitBreedomics collection |
| 3 | LDHD_1step<sub>jctLH</sub> |  | 506 | 1265 (253) | FruitBreedomics collection |
| 4 | IDHD |  | 506 | 1265 (253) | FruitBreedomics collection |
| 5 | LDHD_2step<sub>jctLIH</sub> |  | 506, 506 | 1265 (253) | FruitBreedomics collection |
| 6 | IDHD_125 |  | 125 | 266 | FruitBreedomics collection |
| 7 | IDHD_250 |  | 250 | 266 | FruitBreedomics collection |
| 8 | IDHD_500 |  | 500 | 266 | FruitBreedomics collection |
| 9 | IDHD_1000 |  | 1000 | 266 | FruitBreedomics collection |
| 10 | LDID_125 |  | 125 | 266 | FruitBreedomics collection |
| 11 | LDID_250 |  | 250 | 266 | FruitBreedomics collection |
| 12 | LDID_500 |  | 500 | 266 | FruitBreedomics collection |
| 13 | LDID_1000 |  | 1000 | 266 | FruitBreedomics collection |
| 14 | LDHD_RosBREED<sub>jctLH</sub> |  | 1000 | 772 | RosBREED collection |
| 15 | IDHD_Grove |  | 1000 | 205 | Grove collection |

<sup>a</sup> LDHD\_1step<sub>jctLIH</sub>: low-density validation set imputed to high density using reference markers that intersect all three arrays (junction low, intermediate, and high; jctLIH). LDID: low-density validation set imputed to intermediate density using markers that intersect all three arrays. IDHD: intermediate-density validation set imputed to high density using reference markers that intersect the intermediate- and high-density arrays. LDHD 1STEP<sub>jctLH</sub>: low-density validation set imputed to high density using additional reference markers that intersect the low- and high-density arrays (jctLH). LDHD 2step<sub>jctLIH</sub>: low-density validation set imputed to intermediate density with markers that intersect all three arrays (jctLIH), followed by a second imputation to high density using markers that intersect the intermediate- and high-density arrays. Scenarios 6-13: imputation type with the size of reference panel appended. Scenarios 14-15: imputation type with the imputed dataset appended.

**Figure 2.**
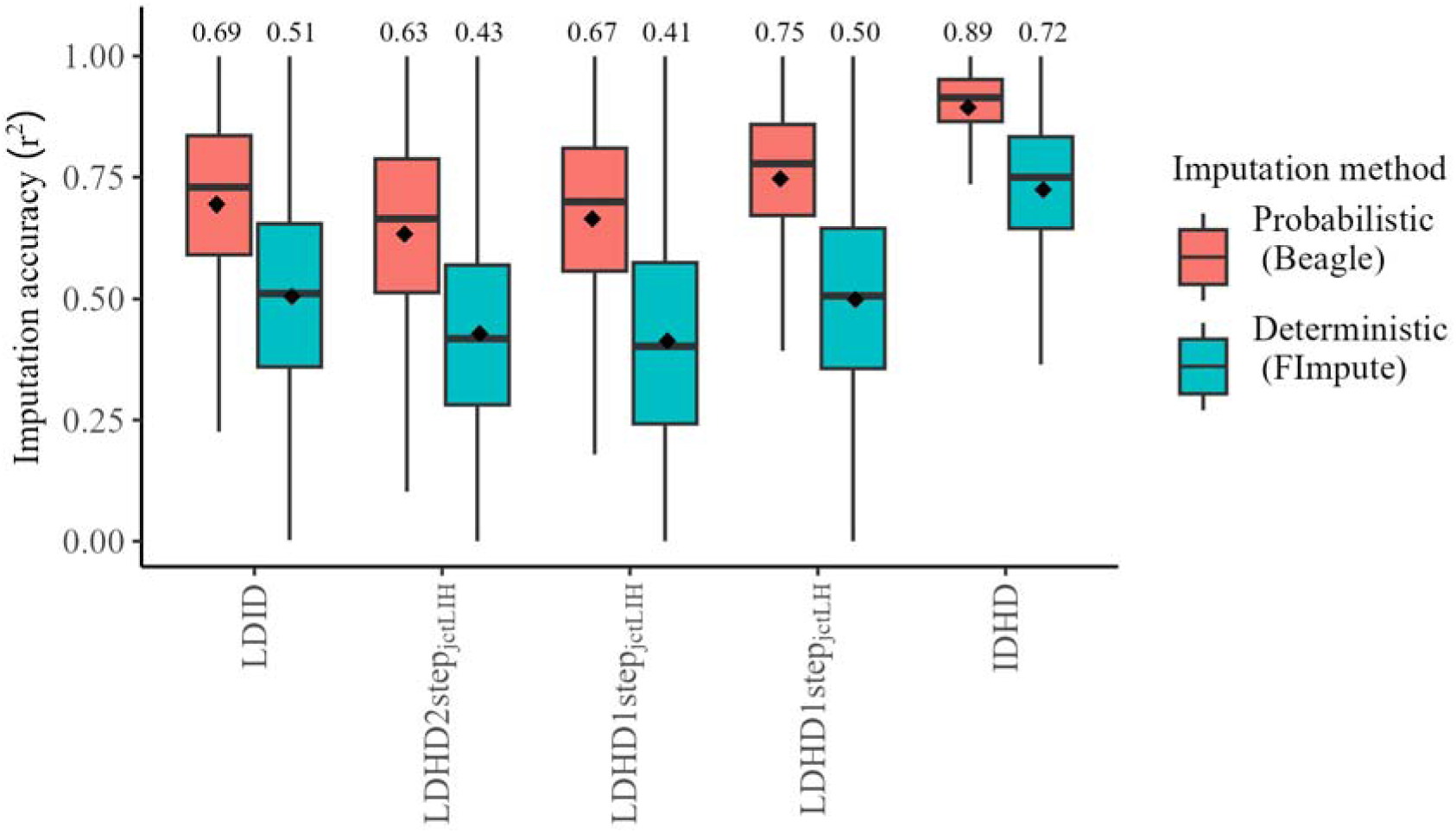
Marker imputation accuracies for each five-fold validation type and method used to perform the imputation. Each method was implemented by a different program (shown in parentheses in the legend). Accuracy was assessed for datasets imputed to intermediate or high density. LDID = low-density imputation to intermediate density. LDHD1step_jctLIH_ = intersecting markers from the low-, intermediate- and high-density arrays were used to impute from low to high density in a single step. LDHD1step_jctLH_ = intersecting markers from the low- and high-density arrays were used to impute from low to high density in a single step. LDHD2step_jctLIH_ = two-step imputation in which intersecting markers from the low- and intermediate-density arrays were used to impute from low to intermediate density, followed by imputation to high density using markers that intersected the imputed intermediate dataset and the high-density array. IDHD = imputation from intermediate to high density. Diamonds indicate means; lines indicate medians for each box plot. Mean imputation accuracy is shown above each box plot.

### 3.4 Imputation accuracy by program

For all scenarios, imputation accuracies produced by the probabilistic method employed by Beagle were consistently higher than those produced by the deterministic method employed by FImpute. The differences in imputation accuracy between the two approaches were significant across the five scenarios (p << 0.05). Imputation accuracies for all imputation scenarios of the Beagle program also ranked consistently across all chromosomes except chromosome 6 (LDID accuracy > LDHD1step_jctLH_ for chromosome 6; LDID < LDHD1step_jctLH_ for all others; Figure S1). By contrast, all imputation types and strategies ranked inconsistently for FImpute.

### 3.5 Two-step vs one-step imputation strategy

The two-step LDHD_jctLIH_ imputation strategy (Table 1; scenario 5) did not consistently improve accuracy over the one-step LDHD_jctLIH_ strategy (scenario 1). Higher marker imputation accuracy was achieved by the two-step strategy (0.43 > 0.41; Figure 2) when using the deterministic approach. However, when the imputation included additional intersecting reference markers between the low- and high-density datasets (LDHD_jctLH_; scenario 3), the two-step strategy was no longer superior (0.50 > 0.43, respectively). Single-step imputations using both jctLIH and jctLH reference markers resulted in higher imputation accuracies for low-to-high-density imputation than the two-step strategy using the probabilistic approach (0.66 > 0.63 and 0.75 > 0.63, respectively; Figure 2). The marker imputation accuracy of the two-step LDHD_jctLIH_ dataset (scenario 5) was higher than the product of the individual accuracies of the LDID and IDHD imputations (0.69 × 0.89 = 0.61 < 0.63 for Beagle and 0.51 × 0.72 = 0.36 < 0.43 for FImpute; Figure 2).

### 3.6 Effect of minor allele frequency on imputation accuracy

Imputation accuracy was positively, but nonlinearly, correlated with minor allele frequency (MAF) and negatively correlated with variation around the mean (Figure 3). Statistically significant increases in imputation accuracy were observed up to MAF values between 0.23 and 0.24 for the probabilistic imputation scenarios and between 0.26 and 0.29 for the deterministic imputation approaches (Table S1). Marker imputation accuracy plateaued above these thresholds.

**Figure 3.**
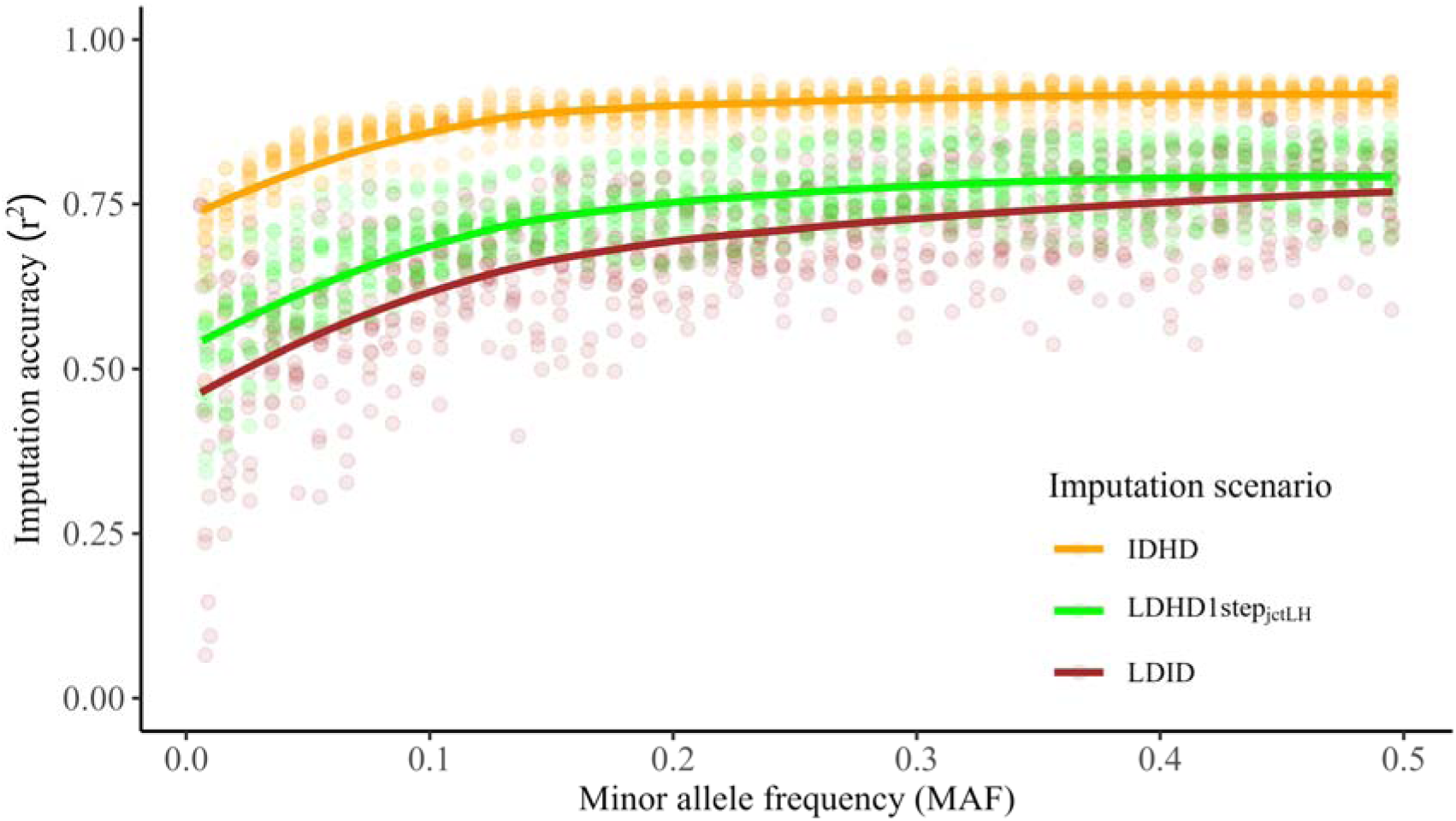
Mean imputation accuracy as a function of minor allele frequency. Imputation accuracy was generated by the probabilistic method for intermediate-density to high-density (IDHD), low-density to high-density (LDHD1step_jctLH_), and low-density to intermediate-density (LDID) imputation scenarios. Mean imputation accuracy was calculated as the average of all marker accuracies in incremental bins of 0.01.

### 3.7 Effect of reference panel size on imputation accuracy

As the number of individuals in the reference panel increased, marker imputation accuracy improved. Doubling the initial reference panel size increased imputation accuracy by almost 0.05 for the IDHD imputation scenario and by 0.06 for the LDID scenario (Figure 4). Doubling the reference panel size again further increased accuracy by 0.03 and 0.05, respectively. A final doubling of the reference panel size in the IDHD scenario resulted in a mean imputation accuracy increase of just under 0.02, suggesting a plateau. In the LDID scenario, the same increase in reference panel size still increased accuracy by almost another 0.05. The results suggest that approximately 2,000 reference-panel accessions would be needed to increase LDID imputation accuracy to that of IDHD imputation using 125 reference-panel accessions.5

**Figure 4.**
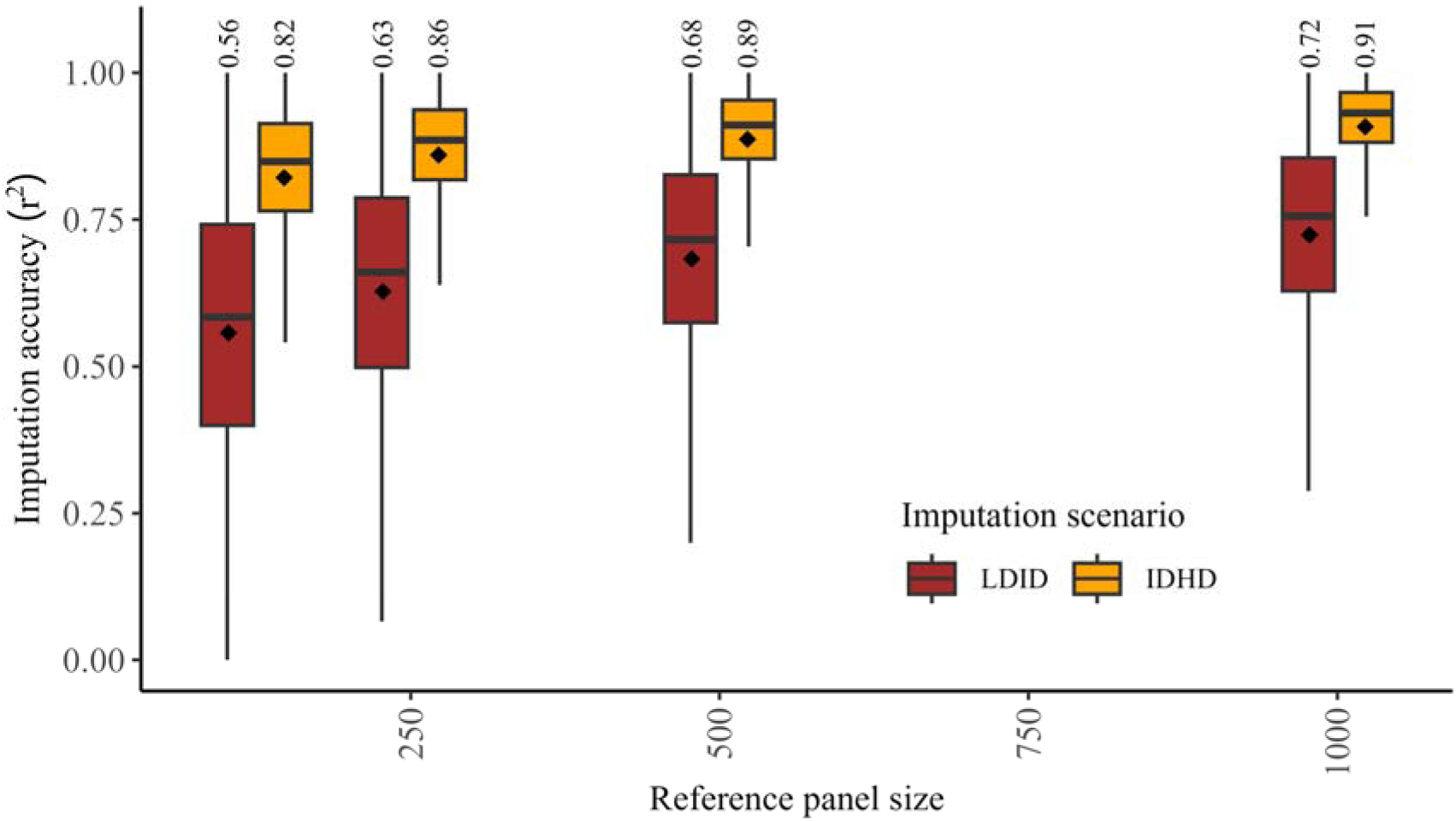
Imputation accuracy as a function of increasing reference panel size. Low-density to intermediate-density (LDID) and intermediate-density to high-density (IDHD) imputations generated by the probabilistic method are shown.

### 3.8 Effect of reference-to-imputed marker distance on imputation accuracy

Accuracy decreased as the distance between imputed SNPs and their nearest reference markers increased (p < 1.18 × 10^-4^; Figure 5a). This trend continued to a point after which the decline in marker imputation accuracy became highly variable, suggesting a loss of linkage between the imputed and intersecting reference markers. Imputation accuracy appeared to increase as regions with larger gaps (Figure S2a) were filled in with additional reference markers on the intermediate-density array. Increased accuracy was also achieved for telomeric regions in IDHD imputation scenarios where there was better coverage of intersecting reference markers in these regions (cf. Figure S2a,b). Corresponding imputed regions on the intermediate-density array (i.e., imputation from intermediate density using additional reference markers that intersected the high-density array) showed increased accuracy (cf. Figure S2a,b).

### 3.9 Effect of linkage disequilibrium on imputation accuracy

Linkage disequilibrium between the imputed markers and reference SNPs was more strongly associated with marker imputation accuracy than marker distance. As linkage disequilibrium increased, accuracy increased and became less variable (Figure 5b).

**Figure 5.**
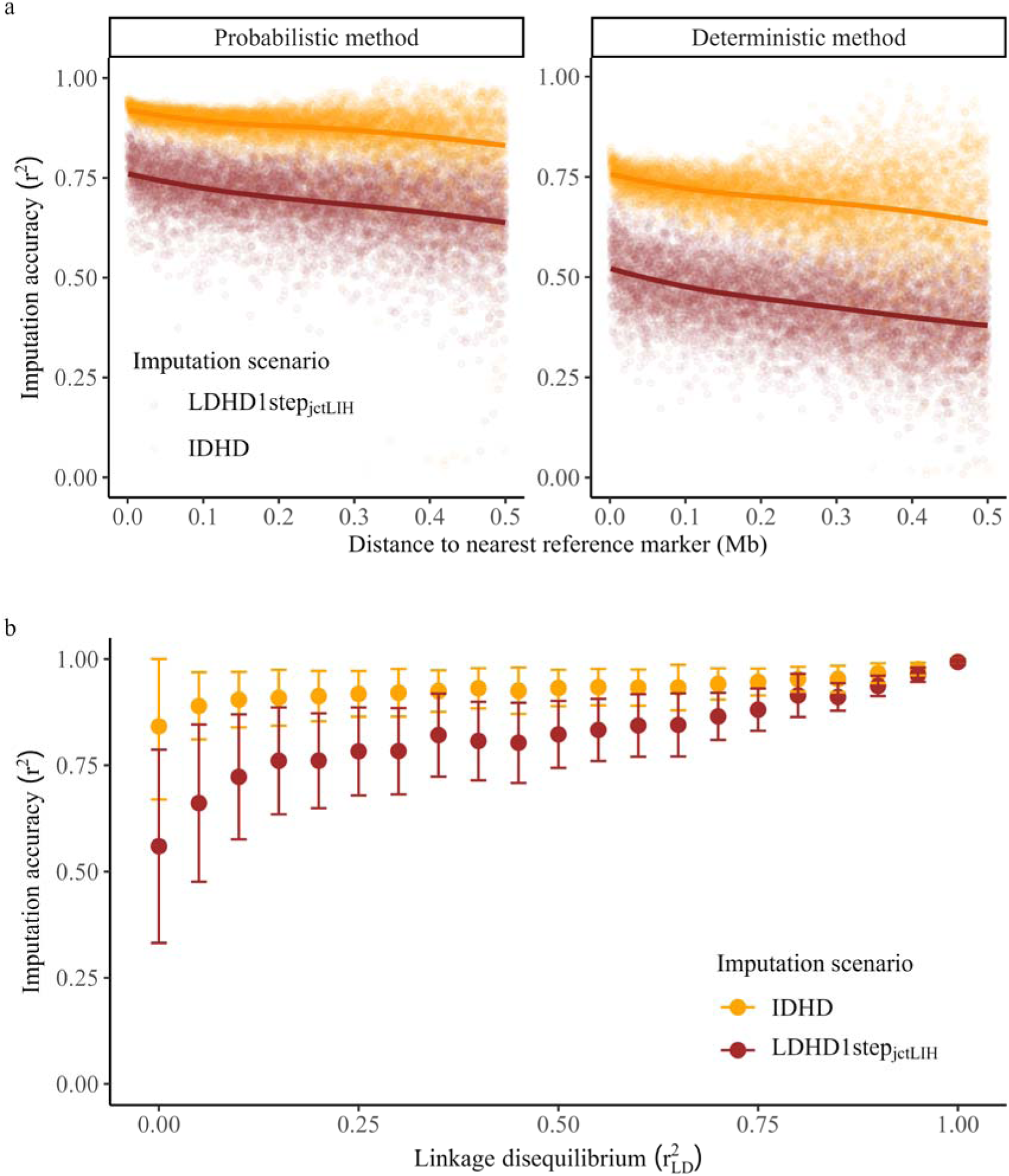
Imputation accuracy as a function of two variables. (a) Distance between the imputed marker and its nearest reference marker. The r² accuracies generated by the probabilistic and deterministic methods for the intermediate-density to high-density (IDHD) and low-density to high-density (LDHD1step_jctLIH_) imputations are shown across increasing distances to the nearest reference marker. (b) Linkage disequilibrium, showing higher marker imputation accuracy and lower variation as linkage disequilibrium between the markers increased. Both low-density to high-density (LDHD1step_jctLIH_) and intermediate-density to high-density (IDHD) imputation scenarios are shown.

### 3.10 Beagle dosage R2

The squared correlation (imputation accuracy) and allele dosage squared from Beagle (Beagle dosage R² or DR2) were highly correlated (Figure 6). Correlation values ranged from 0.89 to 0.94 in the five-fold validation studies, even for chromosomes with lower imputation accuracies. DR2 showed a similar relationship with LD to that observed for r² (Figure S3). DR2 values for the RosBREED and Grove dataset imputations agreed with those from the large reference set imputations (means = 0.77 and 0.91, respectively). The estimated accuracy was upwardly biased for both LDHD1step_jctLIH_ and IDHD imputation types, although the bias was more pronounced for IDHD. An accuracy of 0.76 was estimated for the imputed low-density RosBREED dataset to high density using the regression equation relating dosage R² to five-fold validation accuracy for low-to-high-density imputation. An accuracy of 0.85 was estimated for the imputed intermediate-density Grove dataset to high density.

**Figure 6.**
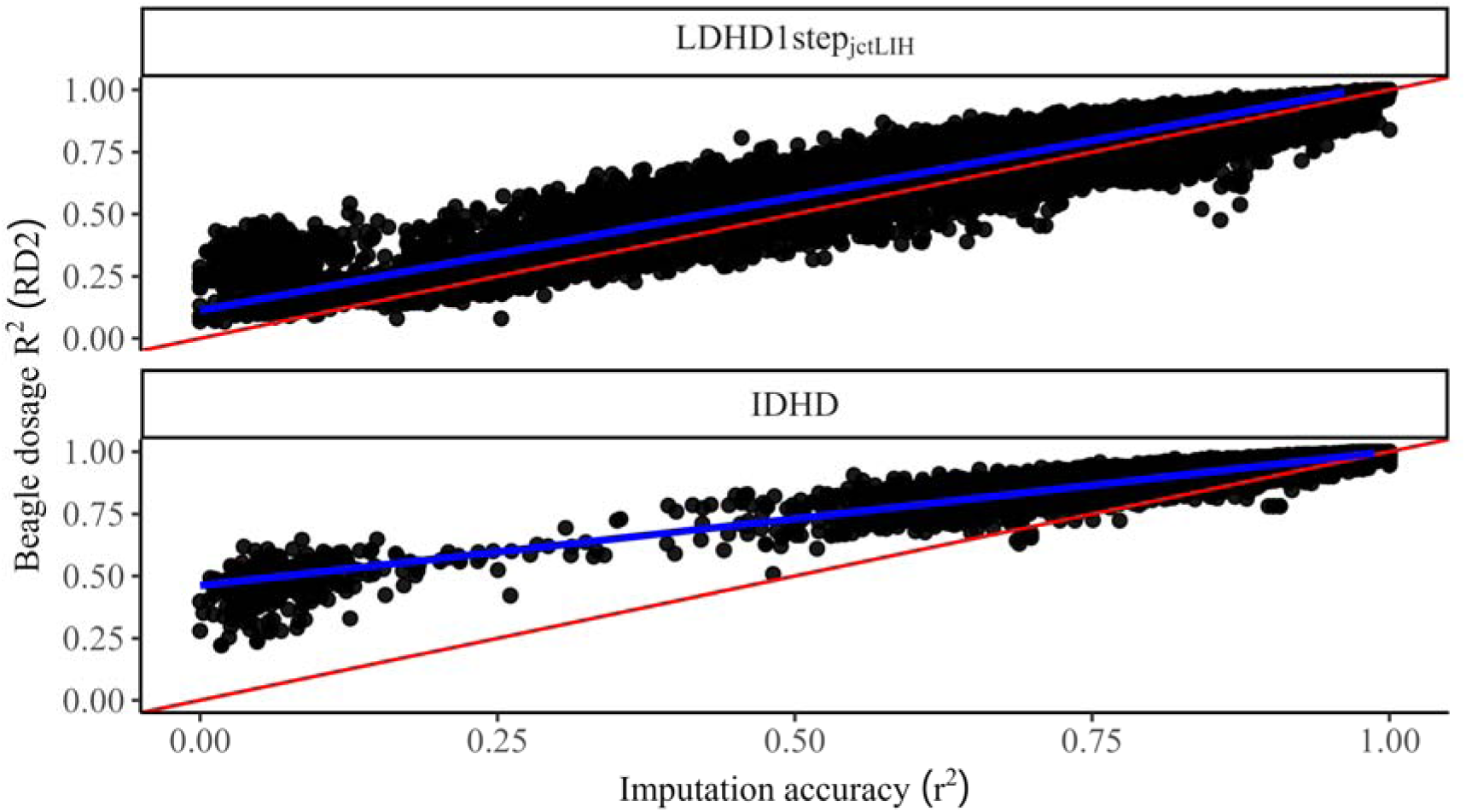
Association between Beagle dosage R² and imputation accuracy (r²) for low-to-high-density and intermediate-to-high-density imputation scenarios. The red line is y = x, whereas the blue line is the regression line.

## 4 Discussion

This study evaluated the accuracy of genotype imputation across apple datasets generated using SNP arrays of different marker densities, with the aim of identifying approaches suitable for integrating apple genotypic data without pedigree information. We found that the probabilistic approach consistently outperformed the deterministic approach across all imputation scenarios. However, two-step imputation generally failed to improve accuracy over direct single-step imputation. Imputation of the low-density dataset to high density achieved only moderate accuracy, despite higher accuracies being obtained when imputing from intermediate-density markers. Together, these findings highlight the opportunities and limitations of using imputation to integrate historical apple genomic datasets.

### 4.1 Beagle outperformed FImpute in diverse apple populations

Beagle consistently outperformed FImpute in our study. Previous studies have reported discordance among the best-performing software, even within the same species ^[25,41–44]^. Where FImpute performed well, the density of family information was higher than in our datasets. The lower accuracy of FImpute might be due to the use of diverse populations here rather than families, consistent with the suggestion by The FImpute developers highlight the impact of closely related family members on phasing accuracy in low-density datasets ^[12]^. Jung et al ^[27]^ imputed low-density datasets from 86 apple progeny from two parental combinations with 0.95 accuracy when at least one parent was found in the reference population, suggesting that relationships are a limiting factor in the achieved imputation accuracy. Newer versions of Beagle, such as version 5.1 (used here), allow effective population size reduction, which substantially increases imputation accuracy ^[45,46]^. An equivalent setting was not available for FImpute. Additionally, FImpute phasing accuracy is reportedly lower than that of Beagle ^[47]^. It is possible that inaccurate phasing before imputation contributed to lower imputation accuracy in the absence of pedigree information. Taken together, these findings suggest that Beagle’s higher accuracy reflects its suitability for diverse breeding populations where imputation relies on population-level haplotype sharing rather than recent family relationships. In populations with strong family structure and pedigree information, FImpute might perform more favorably.

### 4.2 A stepwise imputation approach is not always more accurate over a one-step imputation

In general, the two-step imputation approach was less accurate than the single-step approach. We used an equal number of 250 accessions for the reference panel at both imputation steps, which could have contributed to the lower accuracy of the two-step approach. Ventura et al ^[25]^ used a two-step imputation approach in cattle in which the intermediate-density reference panel was three times the size of the high-density panel, resulting in higher imputation accuracy than single-step imputation. In another cattle study, single-step imputation provided slightly higher accuracies than two-step imputation ^[48]^. Korkuć et al ^[22]^ compared one- and two-step methods in small cattle populations using different population sizes at each step and found that a small reference population (n = 30) for the intermediate imputation step was less accurate than the single-step approach; this relationship was reversed when the intermediate imputation population size was increased, even though the high-density (second-step) population size was small. Korkuć et al ^[22]^ suggested that errors in the intermediate imputation could propagate to high density, leading to reduced imputation accuracy, consistent with the results of ^[25]^. Given that our imputation accuracy from low to intermediate density was not high, errors might have been amplified when using the two-step imputation approach. If more intermediate-density genotypes are available, this method might still be advantageous, for example, when samples are being imputed to whole-genome sequence density, where the number of samples in the final set is much smaller than the number available at intermediate density.

### 4.3 Imputation accuracy is influenced by minor allele frequency and reference population size

Marker imputation accuracy was positively correlated with minor allele frequency, consistent with studies in other species (He et al., 2015; Ventura et al., 2016; Ma et al., 2013), with noticeable declines when minor allele frequency fell below 0.1. Therefore, depending on the application, removal of markers with low minor allele frequency should be considered where appropriate. Alternatively, the reference population size could be increased. Increasing the size of the reference panel increases observations of rare alleles, thereby improving the probability that the correct haplotype can be inferred ^[49–51]^. In our study, increases in accuracy were still observed when the reference panel size was increased from N = 500 to N = 1,000. Imputation accuracy at low MAFs also improved in other studies ^[52,53]^. Therefore, increasing the reference panel size could counteract reduced accuracy due to rare alleles.

### 4.4 Accuracy is a function of marker density and linkage disequilibrium

There was a negative relationship between the distance between an imputed marker allele on the lower-density arrays and the nearest reference marker allele on the higher-density array and imputation accuracy. This decline in accuracy with distance is consistent with studies in other species ^[41,49,51,54,55]^. As genetic distance and the number of generations increase, recombination progressively shortens inherited haplotypes, reducing linkage disequilibrium. Distance, therefore, becomes an issue when imputing into a population of unrelated individuals, as performed in this study. Our low imputation accuracies from the low- to high-density datasets suggested low linkage disequilibrium and short haplotype blocks in these apple datasets. Therefore, higher-density datasets might be advantageous for imputation in apple.

Higher imputation accuracy was associated with higher linkage disequilibrium between markers, consistent with ^[56]^. This effect was stronger than that of physical distance between markers alone, as supported by the reduced variation in mean accuracy at high linkage disequilibrium compared with lower linkage disequilibrium. In addition to physical distance between markers, low linkage disequilibrium could result from poorly mapped markers or high recombination rates ^[23,57]^. This might explain the low accuracy observed for some markers that were in close proximity to reference markers, consistent with the repositioning of some markers following the release of the ‘Hanfu’ apple whole genome sequence ^[58]^. New genotyping approaches, such as new arrays or targeted genotyping-by-sequencing, should consider including additional markers near recombination hotspots and in sparsely covered genomic regions.

#### Population structure and cross-population imputation

Although the observed PCA overlap and low F*_ST_* indicate that the RosBREED and FruitBreedomics populations retain sufficient shared genetic ancestry to permit cross-population imputation, these populations represent geographically distinct breeding histories with measurable population structure. Therefore, the Beagle DR2 estimates should be interpreted as an estimate of imputation confidence based on the available reference haplotypes, and realized accuracy might be lower in genomic regions where RosBREED-specific haplotypes are not well represented. The moderate imputation accuracy achieved indicates that the FruitBreedomics reference population captures a substantial proportion of the genetic variation present in RosBREED; however, incorporation of a RosBREED-specific high-density reference population would likely improve imputation accuracy and should be investigated further. The estimated imputation confidence indicates that the FruitBreedomics reference panel provides useful, but incomplete, transferability to RosBREED. However, realized imputation accuracy might vary among genomic regions depending on the representation of RosBREED-specific haplotypes within the reference population.

## 5 Conclusion

Imputation accuracy was higher using Beagle than FImpute, and primarily influenced by reference-panel size, minor allele frequency, and linkage disequilibrium between reference and imputed markers, with low-density datasets failing to exceed 0.85 accuracy. For tree-crop populations with small reference panels and limited relatedness, a single-step population-based approach using at least 20K markers is likely to provide the best results, although the effect of including pedigree information should be evaluated further.

## 6 Author contributions

The authors confirm contribution to the paper as follows: study conception and design: Edge-Garza D, Hardner C, Ross E, Fikere M, Evans K; data collection: Edge-Garza D, Peace C; analysis and interpretation of results: Edge-Garza D, Ross E, Fikere M, Peace C; draft manuscript preparation: Edge-Garza D, Ross E. All authors reviewed the results and approved the final version of the manuscript.

## 7 Acknowledgments

D. Edge-Garza was supported by an Australian Government Research Training Program Scholarship administered by The University of Queensland. The authors acknowledge the support of the Queensland Alliance for Agriculture and Food Innovation (QAAFI), a research institute at The University of Queensland established with and supported by the Queensland Department of Primary Industries. C. Peace’s participation was supported by the USDA National Institute of Food and Agriculture Hatch project 7003737, Crop Improvement and Sustainable Production Systems.

The authors acknowledge the computational resources provided by The University of Queensland Research Computing Centre (RCC), including the Tinaroo high-performance computing facility, and the School of Agriculture and Food Sciences for access to the Agro computing server. The authors thank Sook Jung for assistance in interpreting information available through the Genome Database for Rosaceae and Nicholas Howard for assistance in resolving discrepant SNP marker positions. The authors also thank Dorrie Main and Kai Voss-Fels for supervision, advice, and feedback during the development of this work. The Department of Natural Resources and Environment, Tasmania, is acknowledged for the management of the Grove collection and permission to sample this collection for genotyping.

## 9 Data availability

All data generated or analyzed during this study are referenced in the Materials and methods section.

FruitBreedomics: The FruitBreedomics dataset by Denancé et al ^[33]^ and used in this study is publicly accessible from the Recherche Data Gouv repository at https://entrepot.recherche.data.gouv.fr/dataset.xhtml?persistentId=doi:10.15454/F5XIVJ.

RosBREED: A curated version of the RosBREED dataset is publicly available from the Genome Database for Rosaceae at https://www.rosaceae.org/publication_datasets under tfGDR accession number tfGDR1038, and through GIGWA at https://gigwa.rosaceae.org/gigwa/ under the database name *RosBREED_Vanderzande_et_al_2019_AB_apple*.

Grove: The Grove genotypic dataset is to be included in an upcoming separate publication. In the meantime, enquiries regarding potential access to this dataset should be directed to Cameron Peace at.

