## Supplemental Figures and Table for "Factors affecting SNP array imputation accuracy in apple (*Malus domestica* Borkh)"

### Electronic supplementary information

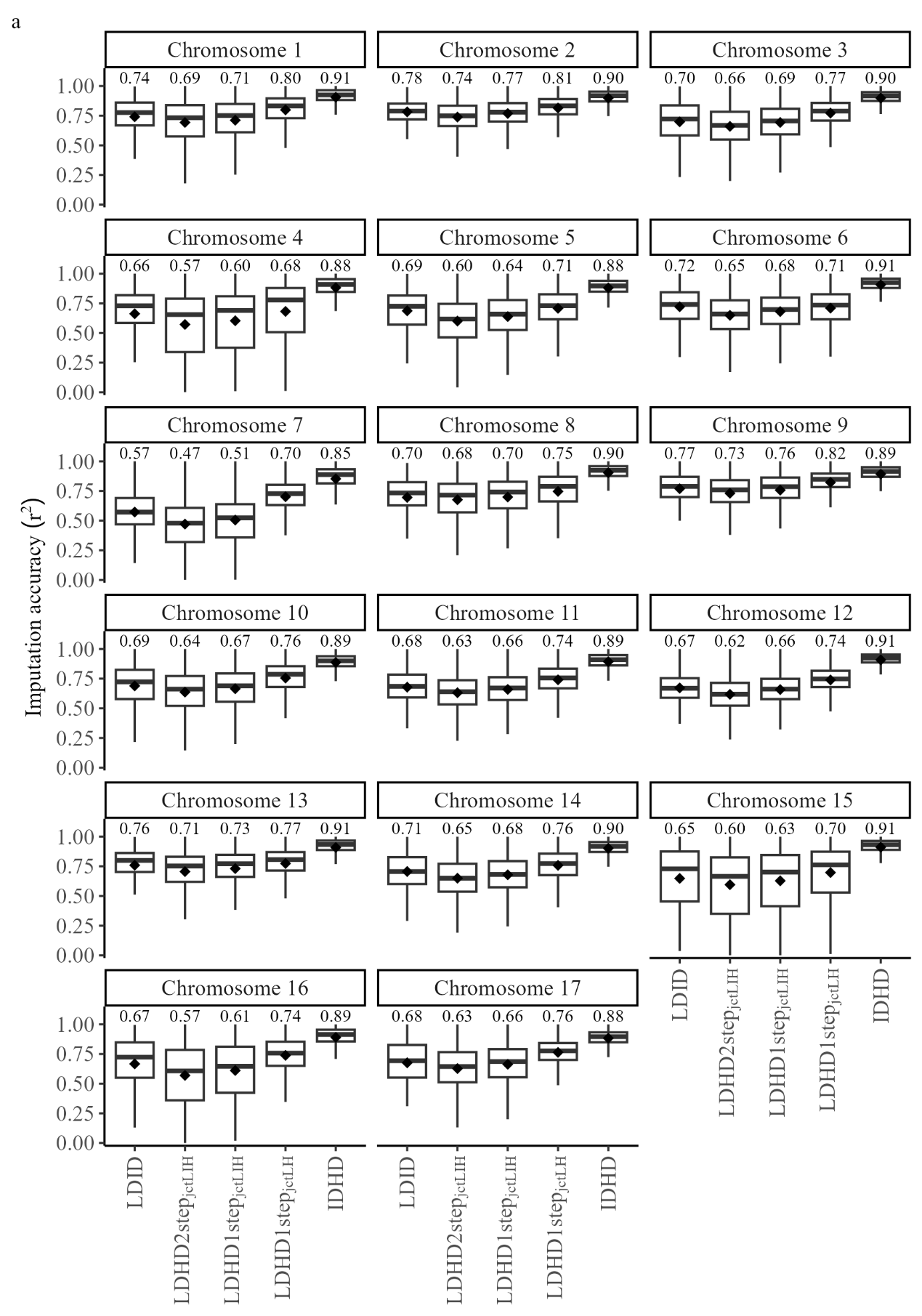

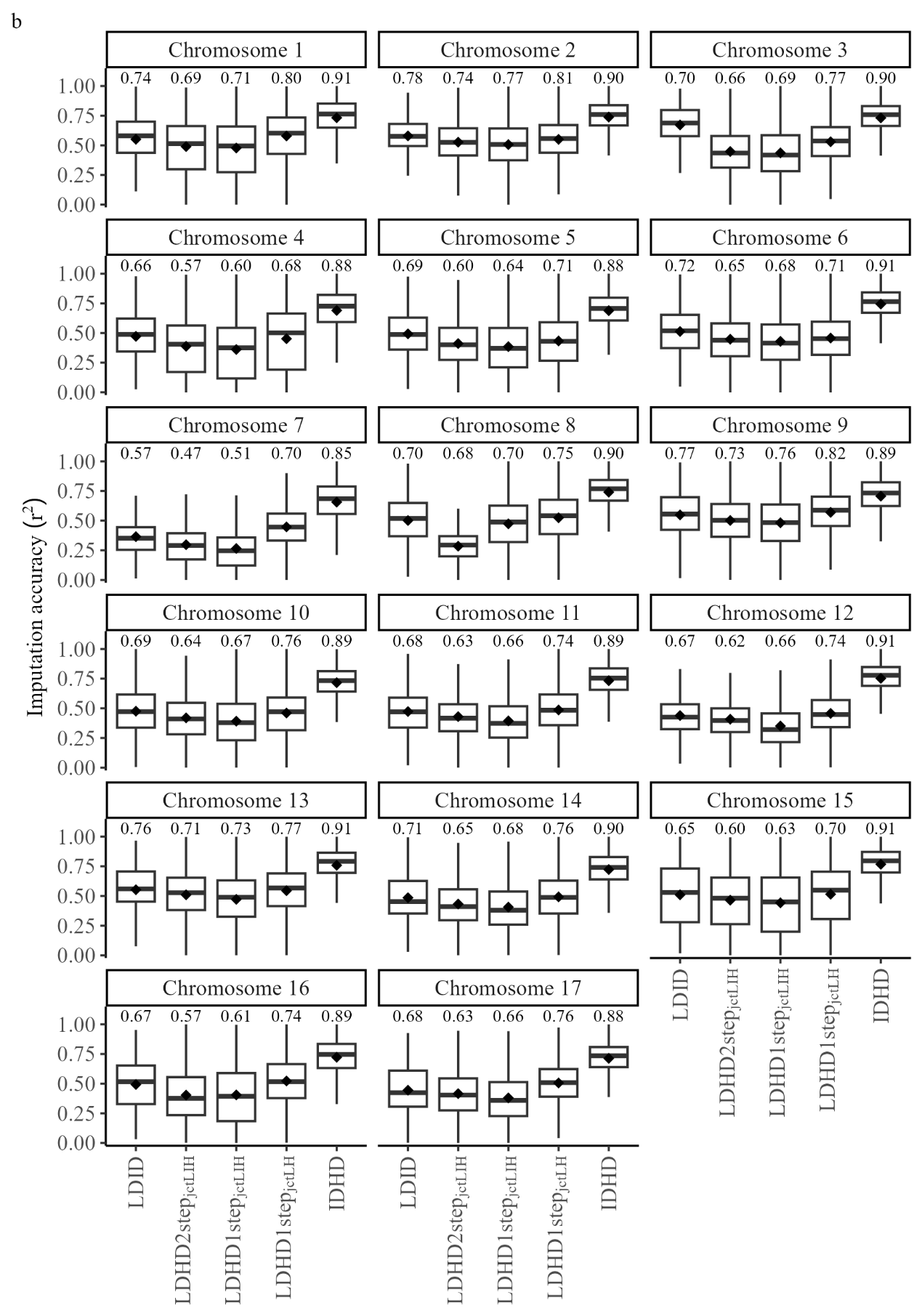

Figure S1. Chromosomal imputation accuracies for each imputation type and program used to perform the imputation, with each program employing different strategies. (a) The Beagle program clusters haplotypes and uses an HMM to assign probable haplotypes to the missing data, and (b) FImpute uses sliding windows of decreasing length for each iteration until a matching haplotype is found. Accuracy was assessed for datasets imputed to intermediate or high density. LDID = low-density imputation to intermediate density. LDHD1step_jctLIH_ = intersecting markers from the intermediate- and high-density arrays were used to impute from low to high density in a single step. LDHD1step_jctLH_ = intersecting markers from the low- and high-density arrays were used to impute from low to high density in a single step. LDHD2step = two-step imputation in which intersecting markers from the low- and intermediate-density arrays were used to impute from low to intermediate density, followed by imputation from the imputed intermediate dataset to high density using markers that intersected the high-density array. IDHD = imputation from intermediate to high density. Diamonds indicate means; lines indicate medians for each box plot.

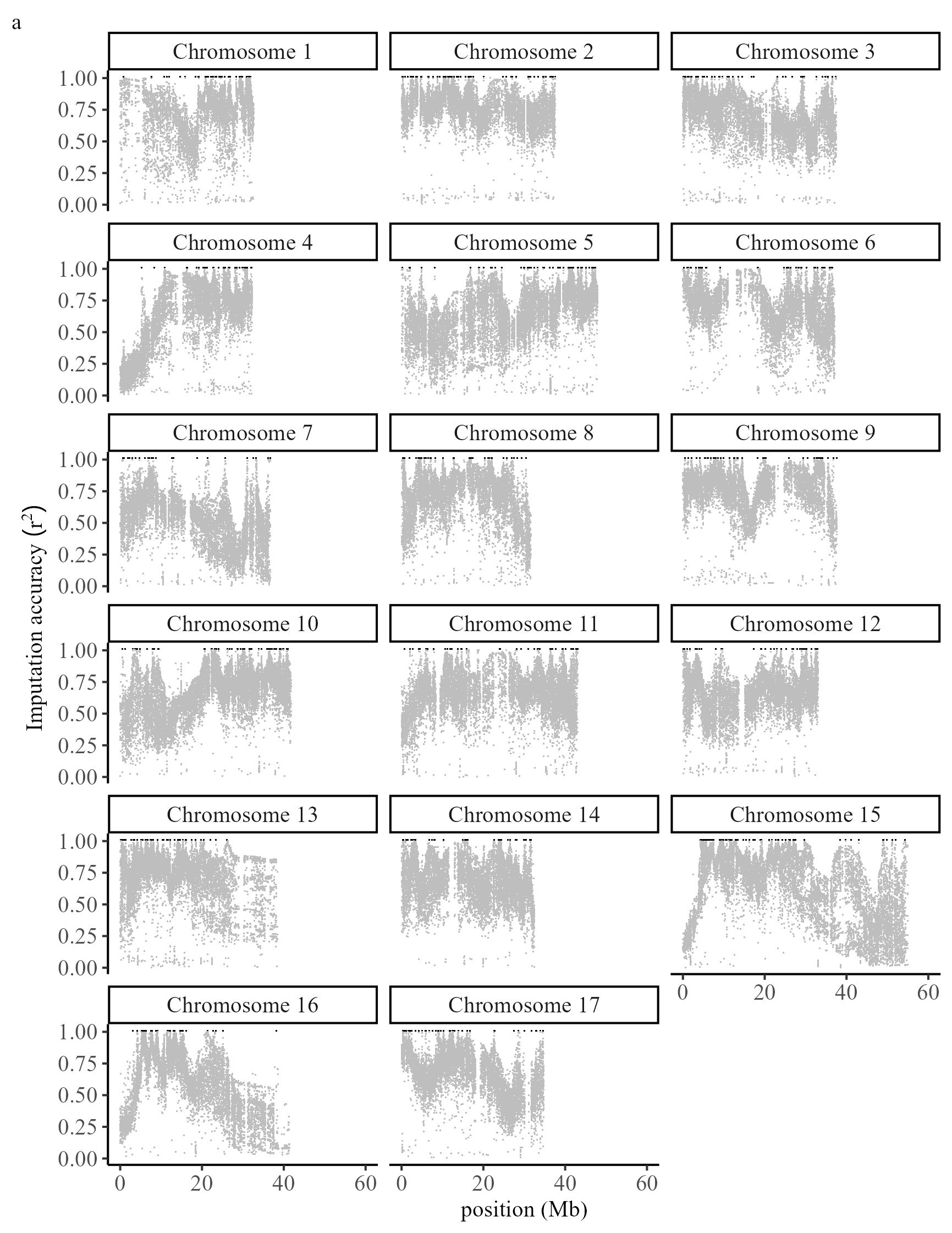

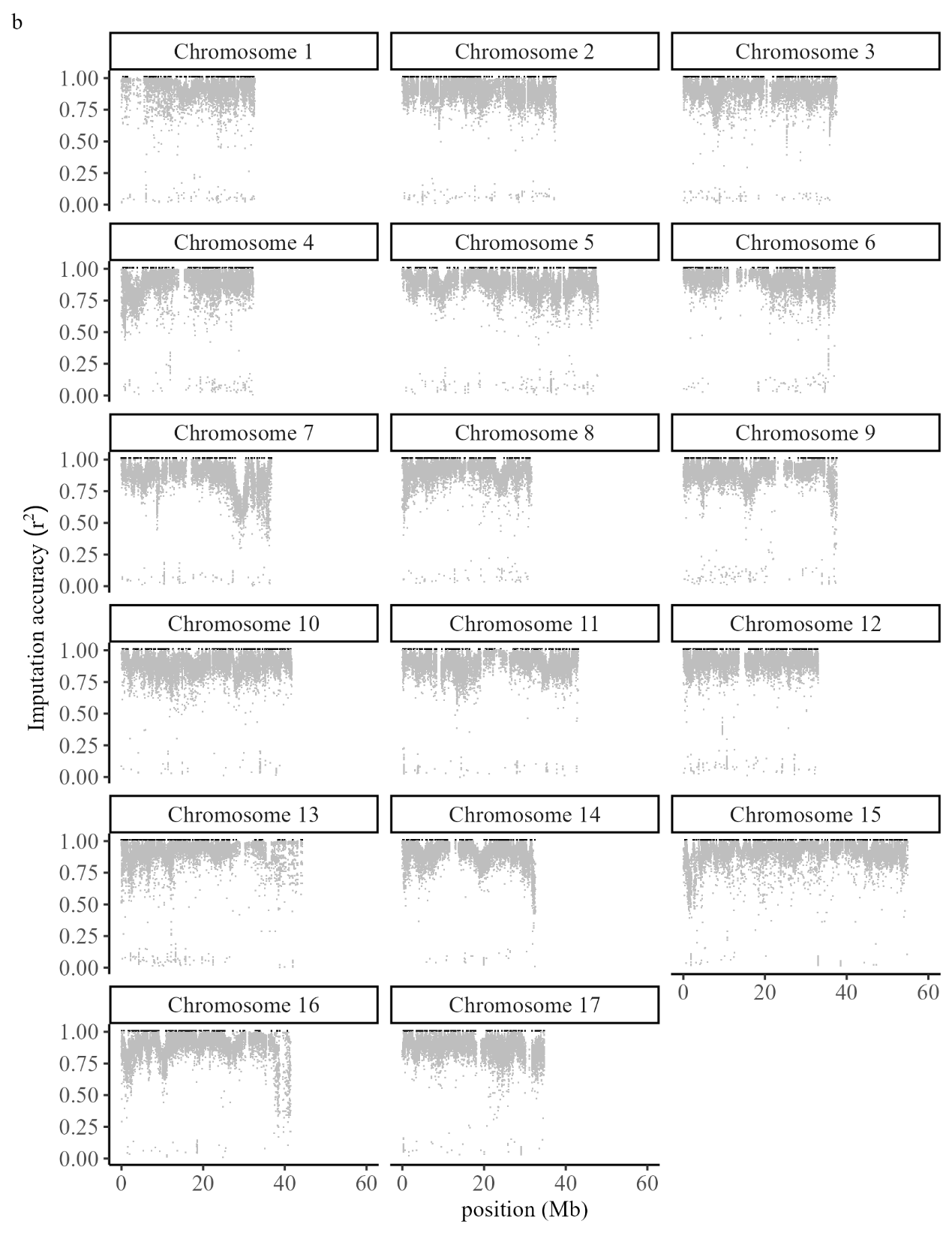

Figure S2. (a) LDHD1step_jctLIH_ and (b) IDHD imputation with Beagle showing marker imputation accuracy across all positions of each chromosome (number of imputation iterations = 5; each marker position shows the mean imputation accuracy). LDHD1stepjctLIH = single-step imputation from low to high density. IDHD = imputation from intermediate to high density.

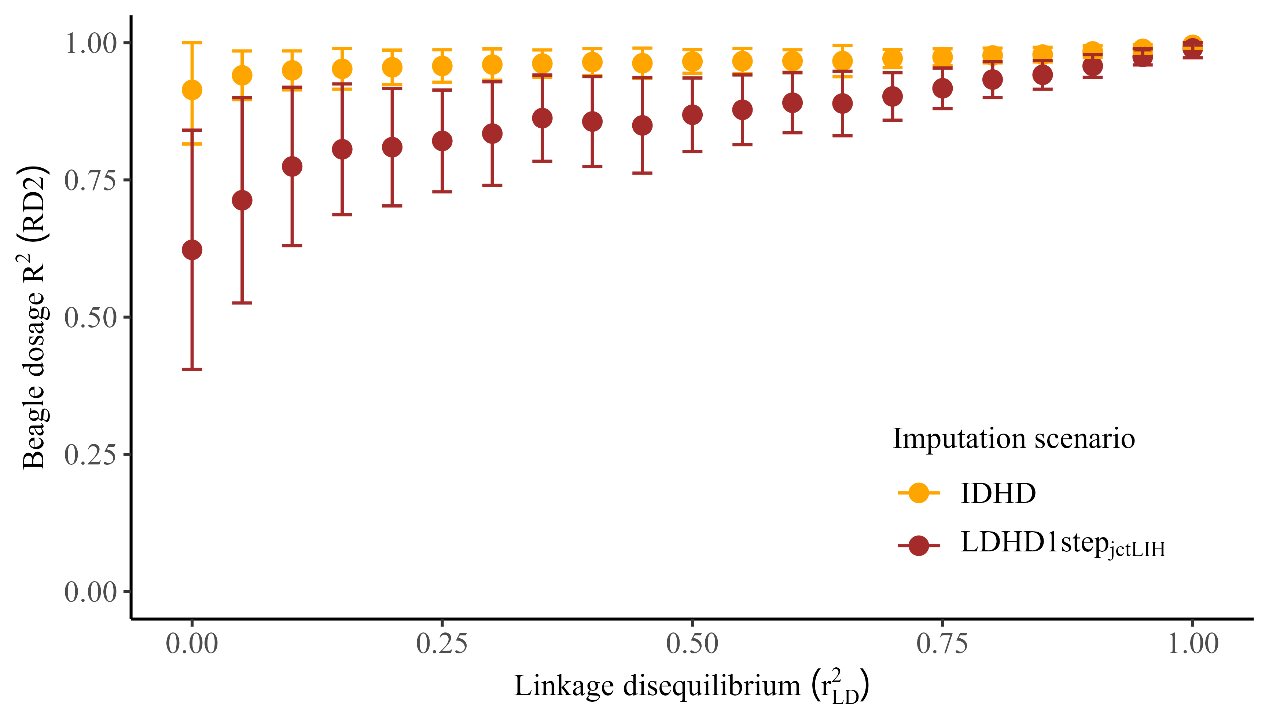

Figure S3. Beagle dosage R² as a function of linkage disequilibrium (r²_LD_), showing a similar pattern to that of the squared correlation (r²) as a function of LD in Figure 7b. At low linkage, mean marker imputation accuracy is demonstrably lower and has a higher standard deviation around the mean.

Table S1. Minor allele frequency (MAF) threshold below which incremental decreases in imputation accuracy (r²) were statistically significant (p ≤ 0.05). Imputation accuracy was measured for incremental MAF bins of 0.01 from 0 to 0.5.

| Imputation scenario | Beagle (probabilistic) | FImpute (deterministic) |
| --- | --- | --- |
| LDID | 0.23 | 0.25 |
| LDHD2step_jctLIH_ | 0.23 | 0.26 |
| LDHD1step_jctLIH_ | 0.23 | 0.26 |
| LDHD1step_jctLH_ | 0.23 | 0.27 |
| IDHD | 0.24 | 0.29 |
